# Metabolic modulation induces extracellular matrix and synaptic remodeling at the dorsal horn of the spinal cord in mice with sciatic chronic constriction injury

**DOI:** 10.64898/2026.12.16.774531

**Authors:** Valentina Lagos-Rodríguez, Ernesto Miquel, Rodrigo Yarzábal, Natalia Lago, Javier Nogueira, Patricia Cassina

**Affiliations:** Unidad Académica de Histología y Embriología, Facultad de Medicina, Universidad de la República, Montevideo, Uruguay; Unidad Académica de Fisioterapia, Facultad de Medicina, Universidad de la República, Montevideo, Uruguay; Departamento de Biología Celular, Fisiología e Inmunología, Instituto de Neurociencias, Universitat Autònoma de Barcelona

**Keywords:** Chronic constriction injury, Spinal cord, Metabolic modulation, Extracellular matrix, Perineuronal nets, Synaptic remodeling

## Abstract

Central sensitization in the spinal dorsal horn is a key feature of neuropathic pain, and the extracellular matrix (ECM) is increasingly recognized as a modulator of the synaptic plasticity associated with this process. We previously showed that chronic constriction injury (CCI) of the sciatic nerve impairs spinal cord mitochondrial respiration and increases glial reactivity, and that stimulating mitochondrial respiration with the pyruvate dehydrogenase kinase inhibitor dichloroacetate (DCA) attenuates hyperalgesia. Whether this metabolic intervention also influences ECM organization and synaptic markers in the spinal dorsal horn remained unknown. Here, we assessed selected ECM and synaptic markers in the superficial dorsal horn of CCI mice treated with DCA or vehicle. In lamina II, aggrecan and Wisteria floribunda agglutinin (WFA) labeling exhibited a predominantly diffuse, interstitial distribution. Both markers progressively decreased in the ipsilateral dorsal horn following CCI, whereas DCA largely prevented these reductions, preserving labeling close to naïve levels. Regarding synaptic markers, GAD67 immunoreactivity, which reflects inhibitory neuronal elements, decreased following CCI and was preserved by DCA. Three-dimensional confocal analysis of the excitatory presynaptic marker vGLUT2 and the postsynaptic marker PSD-95 revealed no significant changes in puncta density after CCI. However, both markers showed increased puncta volume and fluorescence intensity, along with increased vGLUT2–PSD-95 apposition density, suggesting alterations in the structural features and spatial association of excitatory pre- and postsynaptic elements rather than an increase in synapse number. DCA attenuated these changes. Together, these findings demonstrate that CCI is associated with alterations in the labeling and distribution of selected ECM and synaptic markers in the spinal dorsal horn, which are largely prevented by DCA treatment. These results highlight ECM-associated changes as an additional component of spinal alterations in neuropathic pain and suggest that metabolic modulation may help preserve ECM and synaptic organization.

## Introduction

Neuropathic pain is characterized by a state of hyperexcitability within the central nervous system (CNS), which amplifies the processing of nociceptive (pain) signals (Basbaum et al., 2009). This phenomenon, termed central sensitization, is characterized by persistent hyperexcitability of nociceptive neurons within the dorsal horn (Sandkühler, 2007), driven by maladaptive neural plasticity (Kuner, 2010), and represents a major mechanism underlying the initiation and persistence of chronic neuropathic pain (Finnerup et al., 2016; Li et al., 2021). In particular, spinal central sensitization has been identified as a critical contributor to this process (Woolf, 1989).

Several mechanisms of synaptic plasticity contribute to central sensitization, including alterations in glutamatergic neurotransmission, NMDA receptor–mediated hypersensitivity, and the loss of tonic inhibitory control (disinhibition) (Basbaum et al., 2009). Synaptic plasticity associated with central sensitization involves changes in synaptic morphology and molecular composition. These include alterations in dendritic spine morphology, postsynaptic receptor composition, and synaptic nanostructure, which collectively influence synaptic strength and function and contribute to the persistent enhancement of excitatory transmission (Biederer et al., 2017; Kuner, 2010; Tang et al., 2016; Woolf, 2011).

Beyond excitatory and inhibitory synaptic remodeling, the extracellular matrix (ECM) has emerged as an important regulator of synaptic plasticity, providing structural and molecular cues that influence synaptic organization, neuronal excitability, and the stability and remodeling of synaptic connections. In the CNS, the ECM is organized not only into specialized structures, such as perineuronal nets (PNNs), but also as a widespread interstitial matrix distributed throughout the neuropil. PNNs are condensed ECM structures that form lattice-like assemblies surrounding the somata and proximal dendrites of selected neurons enriched in chondroitin sulfate proteoglycans (CSPGs), hyaluronan, and associated glycoproteins. These molecules play a key role in regulating synaptic stability and constraining or enabling experience-dependent plasticity (Dityatev et al., 2010; Frischknecht & Seidenbecher, 2012; Sorg et al., 2016). In contrast, the diffuse, interstitial ECM is distributed throughout the neuropil, interwoven among neuronal and glial processes, synapses, and other cellular elements, rather than forming discrete structures around neuronal somata. It is an integral component of the extracellular space, which comprises the narrow, fluid-filled spaces surrounding neural cells and contains interstitial fluid in communication with the cerebrospinal fluid (Nicholson & Hrabětová, 2017). Its molecular constituents, including hyaluronan, CSPGs, and specific associated link proteins, assemble into hydrated extracellular structures that shape the neural microenvironment and may influence the diffusion of ions, neurotransmitters, and signaling molecules, thereby modulating intercellular communication (Nicholson & Hrabětová, 2017). Although the functional roles of this diffuse ECM component in the mature CNS remain less well understood than those of specialized structures such as PNNs, its widespread distribution suggests a potentially important contribution to neuronal connectivity, synaptic function, and experience-dependent plasticity (Nicholson & Hrabětová, 2017; Zimmermann & Dours-Zimmermann, 2008).

Accumulating evidence indicates that ECM remodeling, particularly that involving PNNs, also contributes to the maladaptive plasticity of nociceptive circuits. Peripheral nerve injury (PNI), for example, can trigger microglia-mediated PNNs degradation in the spinal dorsal horn, enhancing the activity of nociceptive projection neurons and promoting pain hypersensitivity (Tansley et al., 2022). More recent findings further suggest that alterations in PNNs organization within supraspinal pain-related regions may contribute to neuropathic pain (Mascio et al., 2025). Nevertheless, compared with the extensive evidence linking ECM and PNNs remodeling to synaptic plasticity in other neurological contexts, their contribution to chronic pain and persistent central sensitization remains comparatively underexplored. In particular, whether and how changes in the diffuse, neuropil-associated ECM influence the function and plasticity of nociceptive circuits remains an important open question.

Although glial cells are major contributors to the synthesis of several molecular components of the CNS ECM, they also play a central role in its degradation and turnover. ECM remodeling is regulated by the functional state of different glial populations, particularly astrocytes and microglia, through the release of proteases and, in the case of microglia, phagocytic clearance. These processes are particularly active under inflammatory and neurodegenerative conditions, where increased protease activity and glial reactivity can promote extensive ECM remodeling, including PNN degradation. As mentioned above, in the context of chronic pain, Tansley et al. (2022) demonstrated that microglia-mediated PNN degradation around lamina I neurons in the spinal dorsal horn contributes to the maladaptive plasticity of nociceptive circuits following spared nerve injury (SNI). These findings provide direct evidence linking glial-mediated ECM remodeling to spinal nociceptive plasticity and support the possibility that glial regulation of the extracellular microenvironment contributes to the mechanisms underlying persistent pain.

In this context, previous evidence indicates that chronic pain is associated with impaired mitochondrial bioenergetics in the spinal cord, particularly in conjunction with increased glial reactivity. In experimental models of persistent inflammatory and neuropathic pain, reduced mitochondrial respiratory function in the spinal cord coincides with pronounced astrocytic and microglial reactivity. Importantly, pharmacological stimulation of mitochondrial oxidative metabolism with dichloroacetate (DCA), a pyruvate dehydrogenase kinase inhibitor that promotes pyruvate dehydrogenase activation and the oxidative metabolism of pyruvate, restores spinal cord mitochondrial respiratory function. In addition, DCA treatment reduces astrocytic and microglial reactivity and attenuates pain-related hypersensitivity (Lagos-Rodríguez et al., 2020). Together, these findings support a role for mitochondrial dysfunction in maintaining chronic pain and suggest that metabolic modulation may influence glial functional states and, consequently, processes involved in regulating the spinal cord microenvironment.

Considering that glial cells are involved in both metabolic alterations and ECM remodeling in chronic pain, it remains unknown whether the bioenergetic dysfunction observed in the spinal cord is also associated with changes in ECM organization, and whether these changes can be modified by metabolic intervention. Moreover, whether metabolic modulation is accompanied by changes in excitatory and inhibitory synaptic organization remains unexplored. Therefore, this study investigates whether metabolic modulation with DCA influences spinal cord ECM components and markers of excitatory and inhibitory synapses, providing new insights into the potential links between mitochondrial function, extracellular microenvironment remodeling, and maladaptive synaptic plasticity in chronic pain.

## Methods

### Animals

All experimental and surgical procedures using laboratory animals were approved by the Institutional Animal Committee: Comisión Honoraria de Experimentación Animal de la Universidad de la República (CHEA; https://chea.edu.uy/); protocol # 070153-000528-14 and # 070153-000651-19, conducted according to the Uruguayan National Law (# 18,611), guidelines of the European Commission on Animal Care and the NIH Guide for the Care and Use of Laboratory Animals.

Adult male C57BL/6 mice (8 weeks old, weighed 25-30 g at the time of the lesion) were maintained in a controlled environment (12-hour light–dark cycle; 20 ± 1°C) with ad libitum access to food and water. A total of 46 mice were randomly assigned to the experimental groups: 30 for immunofluorescence (including behavioral assessments) and 16 for Western blot analysis, with specific group sizes (*n*) detailed in each figure legend. No animals were excluded, and investigators were blinded to treatment allocation during behavioral testing and image analysis. The results presented here were obtained from spinal cord samples collected from the animals included in our previous manuscript (Lagos-Rodríguez et al., 2020). Behavioral data from this cohort (previously reported as normalized percentages) are provided in Supplementary Figure S3 as withdrawal latencies in seconds to provide functional context for the newly analyzed histological and molecular biology endpoints in the same animals. Nevertheless, the CCI procedure, behavioral assessments, and DCA treatment regimen are described below.

### Chronic constriction injury

Chronic constriction injury (CCI) was induced at the common sciatic nerve following the protocol of Bennett and Xie (Bennett & Xie, 1988). Animals were anesthetized via intraperitoneal (i.p.) injection with ketamine–xylazine (90-10 mg/kg). The common sciatic nerve was exposed at the midthigh level and freed of adhering tissue, and loosely tied with three ligatures (5-0 mononylon Ethilon; Ethicon) spaced approximately 1 mm apart. Following surgery, the incision was closed and disinfected, and mice were kept on a heating pad at 27 °C until full recovery. CCI was performed on the right hind paw (unilateral CCI) as reported previously (Lagos-Rodríguez et al., 2020).

### Treatment

Dichloroacetate (Sigma-Aldrich, Cat. # 347795) was dissolved in drinking water to a final concentration of 500 mg/L, with fresh solutions prepared twice weekly according to established protocols (Martínez-Palma et al., 2019; Miquel et al., 2012). Treatment began on the day of surgery and continued uninterrupted until tissue collection, while control mice received regular drinking water (vehicle). Spinal cord samples were collected at three post-lesion timepoints (3, 7, and 19 days post-lesion [dpl]) for immunofluorescence analyses and at 19 dpl for Western blot analysis, matching the experimental time course previously reported (Lagos-Rodríguez et al., 2020).

### Treatment groups

For immunofluorescence studies, CCI mice were randomly divided into DCA- and vehicle-treated groups, while uninjured mice served as controls (naïve), and comparisons were made between the dorsal horns ipsilateral and contralateral to the lesion. For Western blot analysis, both naïve and CCI mice were divided randomly into vehicle- and DCA-treated groups, and analyses were conducted on ipsilateral L4–L6 spinal cord samples.

### Immunofluorescence

Mice were deeply anesthetized with sodium pentobarbital (50 mg/kg i.p.) and transcardially perfused with 4% paraformaldehyde (PFA) in Dulbecco’s phosphate-buffered saline (DPBS). The lumbar spinal cord (segments L4-L6) was isolated, postfixed in 4% PFA for 24 hours, and cryoprotected in 30% sucrose in DPBS for 48 hours at 4°C before embedding in OCT compound (Tissue-Tek; Sakura), snap-freezing, and storage at -20 °C until processing. We obtained free-floating transverse sections (30 µm thick) using a Leica CM1850 UV cryostat for immunofluorescence processing.

Sections were permeabilized with 0.2% Triton X-100 diluted in DPBS and incubated in a blocking solution containing 10% goat serum, 12% bovine serum albumin, and 0.2% Triton X-100 in DPBS. Subsequently, sections were incubated overnight at 4 °C with the following primary markers: biotinylated wisteria floribunda agglutinin (WFA; 1:500; Sigma-Aldrich, Cat# L1516) and rabbit polyclonal anti-aggrecan antibody (1:500; Millipore, Cat. # AB1031) for ECM labeling; and mouse monoclonal anti-Glutamate decarboxylase 67 antibody (GAD67; 1:500; clone 1G10.2; Millipore, Cat. # MAB5406), mouse monoclonal anti-vesicular glutamate transporter 2 antibody (vGLUT2; 1:500; clone 95E11; Synaptic Systems, Cat. #135 421) and rabbit polyclonal anti-post-synaptic density protein 95 antibody ( PSD-95; 1:300; Abcam, Cat. #ab18258) as synaptic markers. The next day, after washing in DPBS, sections were incubated for 1 h at room temperature with the corresponding secondary reagents: Alexa Fluor 488-conjugated streptavidin (1:500; Invitrogen, Thermo Fisher Scientific, Cat. # S11223) and Alexa Fluor 594-conjugated donkey anti-rabbit IgG (1:500; Invitrogen, Thermo Fisher Scientific, Cat. # A-21207) for ECM detection, or Alexa Fluor 488-conjugated goat anti-mouse IgG (1:1000; Invitrogen, Thermo Fisher Scientific, Cat. # A-11029) for GAD67, Alexa Fluor 594-conjugated goat anti-mouse IgG (1:1000; Invitrogen, Thermo Fisher Scientific, Cat. # A-11032) for vGLUT2, and Alexa Fluor 488-conjugated goat anti-rabbit IgG (1:1000; Invitrogen, Thermo Fisher Scientific, Cat. # A-11034) for PSD-95. Finally, nuclei were counterstained with DAPI (1 μg/ml; Invitrogen, Cat. # D1306) for 10 min at room temperature, and sections were washed in DPBS and mounted on glass slides with PVA-DABCO mounting medium. Negative controls omitting the primary antibodies were included in each experiment.

### Image acquisition

All images were acquired using identical laser and detector settings across experimental groups from laminae II of the ipsilateral and contralateral lumbar dorsal horn. For each animal (*n* = 2–6 per group), 10 spinal cord sections spaced at least 300 µm apart were analyzed; in naïve mice, the left and right dorsal horns were assigned as equivalent ipsilateral and contralateral sides.

Images of WFA, aggrecan and GAD67 were acquired on a Zeiss LSM 880 laser scanning confocal microscope (Carl Zeiss) equipped with a dry EC Plan-Neofluar 20×/0.50 NA M27 objective at the Advanced Bioimaging Unit (UBA), Institut Pasteur de Montevideo and Universidad de la República. For vGLUT2 and PSD-95 analysis, high-resolution z-stacks (9 optical planes, 0.21-µm step size) were acquired on a Leica TCS-SP5-II spectral confocal microscope (Leica Microsystems) using an oil-immersion HCX PL APO 63×/1.40 NA objective with 3× digital zoom at the Confocal Microscopy Unit (UMCE), Facultad de Medicina, Universidad de la República. Three z-stacks were captured across the mediolateral extent of laminae II in each dorsal horn, yielding six z-stacks per section.

### Image analysis

Marker immunoreactivity (IR) was quantified in the superficial spinal cord dorsal horn (laminae II) of L4–L6 sections using Fiji/ImageJ [version 1.54] (NIH). For the analysis of Aggrecan, WFA, and GAD67 total marker immunoreactivity, the superficial dorsal horn was manually delimited with the freehand selection tool, and its mean fluorescence intensity (MFI) was then obtained within that region. For analysis, we reported all MFI values for the ipsilateral side relative to the contralateral MFI.

Prior to synaptic quantification, vGLUT2 and PSD-95 confocal z-stacks were deconvolved using Huygens Professional software (Scientific Volume Imaging), and the resulting deconvolved stacks were used for both 3D puncta segmentation and vGLUT2–PSD-95 contact analysis.

For PSD-95 and vGLUT2 puncta analysis, confocal z-stacks consisting of nine optical sections acquired at 0.21-µm intervals were processed with custom ImageJ macros developed for this purpose and written in the IJ1 macro language. This macro is provided as Supplementary Code, and the analysis workflow is summarised in Supplementary Figure S1. All images of all experimental groups were processed in batches with identical parameters. Briefly, each acquisition file was opened with the Bio-Formats Importer as an XYCZT hyperstack and split into individual channels; the DAPI channel was excluded from quantification. For each marker channel, a duplicate of the stack was binarised using the Otsu automatic thresholding method (dark background). The resulting binary stack was segmented into three-dimensional components with the 3D Manager of the 3D ImageJ Suite (Ollion et al., 2013), and each 3D object was considered a single immunoreactive punctum. The object list was then applied to the original, non-thresholded grayscale channel, and the volume (‘Manager3D_Measure’) and the mean gray value (‘Manager3D_Quantif’) of every object were exported as .csv tables. For each image, the number of particles, the mean particle volume, and the mean fluorescence intensity (MFI) per particle were derived from these tables.

Putative excitatory synaptic contacts (vGLUT2–PSD-95 contacts; Supplementary Figure S2) were quantified in confocal z-stacks immunolabeled for the presynaptic marker vGLUT2 and the postsynaptic marker PSD-95. For each dorsal horn, three z-stacks acquired from laminae II were analyzed. From each nine-plane z-stack, optical planes 1, 5, and 9 were selected for analysis. A 3 × 3 grid was overlaid on each selected optical plane using FIJI (NIH), and five grid regions were analyzed. Within each region, vGLUT2- and PSD-95-positive puncta were manually identified and delineated. Whether PSD-95 was associated with vGLUT2 presynaptic terminals (PSD-95-vGLUT2 contact) was determined by redirecting intensity measurements from binarized PSD-95 masks to the binarized vGLUT2 presynaptic marker. If a binarized vGLUT2 structure overlapped with a binarized PSD-95 structure by at least 1 pixel, then colocalization was considered positive as previously described (Broadhead et al., 2020). The number of vGLUT2–PSD-95 contacts was quantified, together with the mean fluorescence intensity of the vGLUT2- and PSD-95-positive puncta involved in each contact.

All analyses were performed by an experimenter blinded to the experimental group.

### Behavioral assessment

Thermal sensitivity was evaluated between 10:00 AM and 3:00 PM using a Hargreaves apparatus (IITC Life Sciences, Woodland Hills, CA) (Hargreaves et al., 1988), following the testing schedule previously described in Lagos-Rodríguez et al. (2020). After a 30-min habituation period in individual acrylic chambers on a tempered glass surface, a radiant heat source was applied to the plantar surface of both the ipsilateral and contralateral hindpaws. Paw withdrawal latency (PWL, in seconds) was recorded with a 20-s cutoff to prevent tissue damage, and three measurements per paw (separated by at least 6 min) were averaged at each timepoint. Basal measurements were obtained 2 days before surgery, and post-lesion evaluations were conducted at 1, 2, 5, 7, 9, 12, 14, 16, and 19 dpl.

### Western blot

Mice were deeply anesthetized with sodium pentobarbital (50 mg/kg, i.p.), and ipsilateral L4–L6 lumbar spinal cord segments from CCI and naïve mice were rapidly dissected on ice. Samples were homogenized on ice in 300 µL of RIPA lysis buffer (50 mM Tris-HCl, pH 8.0; 150 mM NaCl; 1% Triton X-100; 0.5% sodium deoxycholate; 0.1% SDS) supplemented with 2 mM sodium orthovanadate, sonicated for 2 min on ice, and centrifuged at 12,000 rpm for 20 min at 4 °C. Protein concentration in the supernatant was determined using the bicinchoninic acid (BCA) assay.

Equal amounts of protein (46 µg per lane) were denatured, resolved by electrophoresis on 12% SDS-PAGE gels alongside a pre-stained molecular weight marker (PageRuler Prestained Protein Ladder; Thermo Scientific, Cat. # 26616), and transferred onto nitrocellulose membranes (300 mA for 90 min). Transfer efficiency was verified by Ponceau S staining (Sigma-Aldrich, Cat. # 09189). Membranes were blocked for 1 h at room temperature in 5% bovine serum albumin (BSA) in PBS and incubated overnight at 4 °C in 5% BSA in PBS-T (PBS containing 0.1% Tween-20) with the following primary antibodies: rabbit polyclonal anti-PSD-95 (1:500; Abcam, Cat. # ab18258), mouse monoclonal anti-vGLUT2 (1:800; Synaptic Systems, Cat. # 135 421), and mouse monoclonal anti-α-tubulin (1:3000; Abcam, Cat. # ab7291) as a loading control.

After washing in PBS-T, membranes were incubated for 1 h at room temperature with IRDye 680RD-conjugated goat anti-mouse IgG (1:15,000; LI-COR Biosciences, Cat. # 926-68070) and IRDye 800CW-conjugated goat anti-rabbit IgG (1:15,000; LI-COR Biosciences, Cat. # 925-32211) secondary antibodies in PBS. Immunoreactive bands were visualized using an Odyssey Infrared Imaging System (LI-COR Biosciences) and quantified with Image Studio software (version 5.2.5). Band intensities for PSD-95 and vGLUT2 were normalized to α-tubulin and expressed relative to naïve-vehicle ipsilateral spinal cord controls.

### Data presentation, processing, and statistical analysis

Adobe Photoshop CS6 (Adobe Inc.) was used to assemble and format figure panels when indicated, and GraphPad Prism 10 (GraphPad Software, San Diego, CA, USA) was used for graphing and statistical analyses. Data are expressed as mean ± SEM. Comparisons between two independent groups were analyzed using an unpaired two-tailed Student’s *t*-test. Comparisons among three or more groups were performed using one-way analysis of variance (ANOVA) followed by Tukey’s multiple comparisons post hoc test. Behavioral time-course data were analyzed using two-way repeated-measures ANOVA followed by Tukey’s multiple comparisons post hoc test. A value of p < 0.05 was considered statistically significant. Exact sample sizes (*n*) and statistical values (*F, t,* and *P*) for each experiment are reported in the corresponding figure legends.

## Results

### 1) Decreased Immunoreactivity for Extracellular Matrix Components in the Spinal Cord of CCI Animals

In our previous report, male mice subjected to CCI developed thermal hyperalgesia, as evidenced by a significant reduction in ipsilateral PWL to heat stimuli compared with the contralateral side. DCA treatment significantly improved ipsilateral PWL after 2 days of administration, and this effect persisted throughout the experimental period (Lagos-Rodríguez et al., 2020) (Supplementary Figure S3).

To assess potential alterations in ECM organization following CCI, we analyzed spinal cord sections from all animals collected at the end of the behavioral testing period. We analyzed aggrecan, a major chondroitin sulfate proteoglycan and structural component of the ECM, together with WFA labeling of N-acetylgalactosamine-containing glycoconjugates in these animals at the end of the behavioral test. In naïve animals, both markers showed a heterogeneous distribution across the superficial dorsal horn, as previously described (Sánchez-Ventura et al., 2022). In the dorsal horn, a low proportion of neurons present PNNs and, specifically, almost none in lamina II (Galtrey et al., 2008). Within lamina II, WFA and aggrecan labeling showed a predominantly diffuse pattern throughout the neuropil, gradually decreasing along the ventral-to-dorsal axis. The two signals exhibited extensive spatial overlap, consistent with the presence of chondroitin sulfate-rich ECM components. In contrast, at the lamina II–III interface, ECM organization became more sharply defined, with a predominantly perisomatic, ring-like distribution characteristic of PNNs. Higher-magnification images further revealed that lamina III contained both diffuse ECM labeling and well-defined PNNs, whereas lamina II was characterized predominantly by diffuse labeling, with few clearly identifiable PNNs (Figure 1).

**Figure 1.**
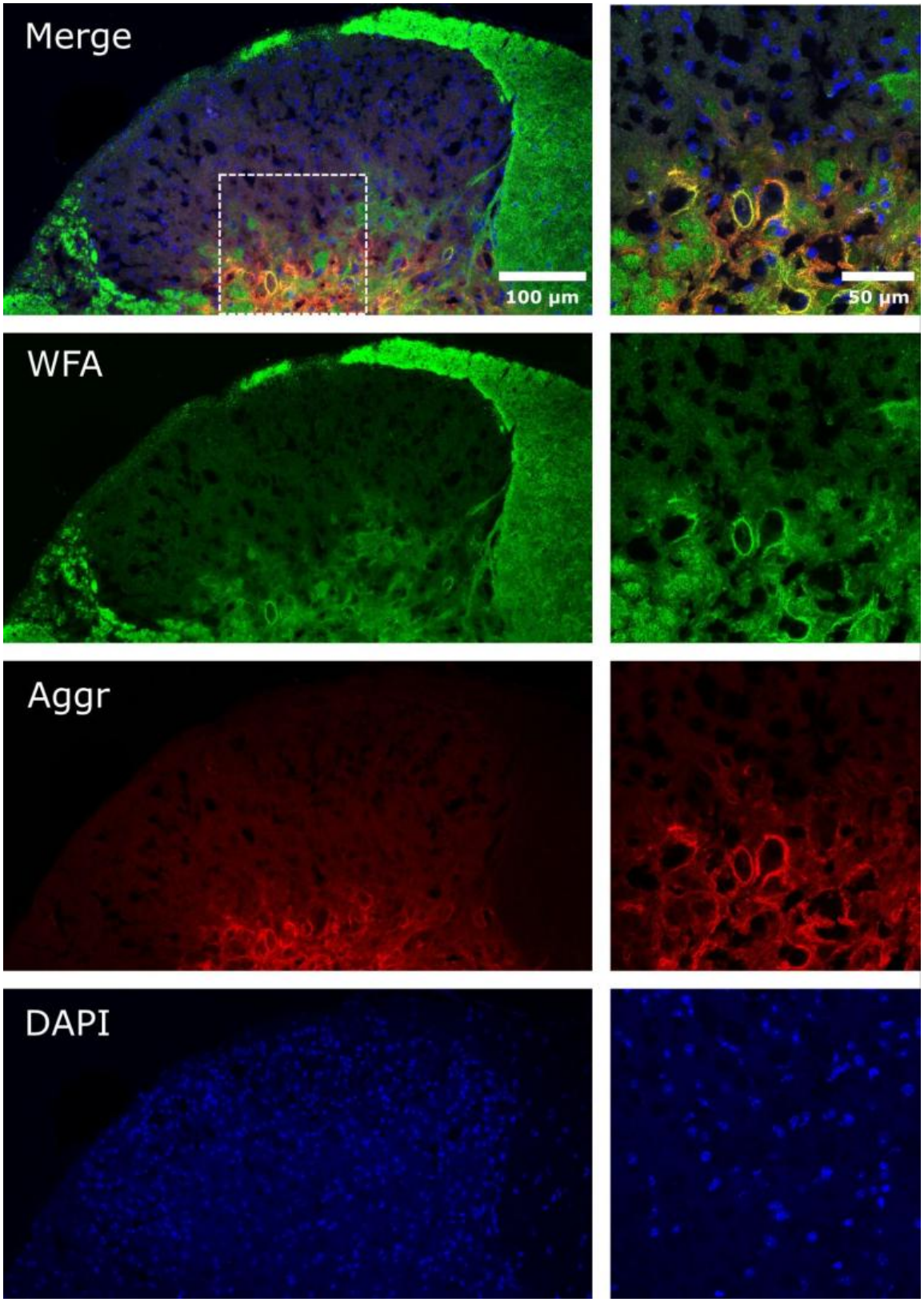
Distribution of WFA and aggrecan in the spinal cord dorsal horn. Medium-magnification TileScan images (left) showing WFA (green), aggrecan (red), and DAPI (blue) labeling across the dorsal horn. Higher-magnification images (right) show the region indicated by the dashed box, highlighting the transition from predominantly diffuse ECM labeling in lamina II to diffuse and perisomatic PNN-like labeling in lamina III. Scale bars = 100 µm (left) and 50 µm (right).

After characterizing aggrecan and WFA labeling in naïve animals, we examined the ipsilateral dorsal horn at 19 days after CCI, a time point at which we had previously observed impaired spinal cord mitochondrial function and behavior, both restored by DCA treatment (Lagos-Rodríguez et al., 2020). The ipsilateral dorsal horn of CCI animals showed a marked reduction in both aggrecan and WFA immunoreactivity compared with naïve controls. This reduction was characterized by a pronounced loss of diffuse ECM labeling in the ipsilateral posterior horn, suggesting substantial ECM remodeling in the superficial dorsal horn during persistent pain (Figure 2).

**Figure 2.**
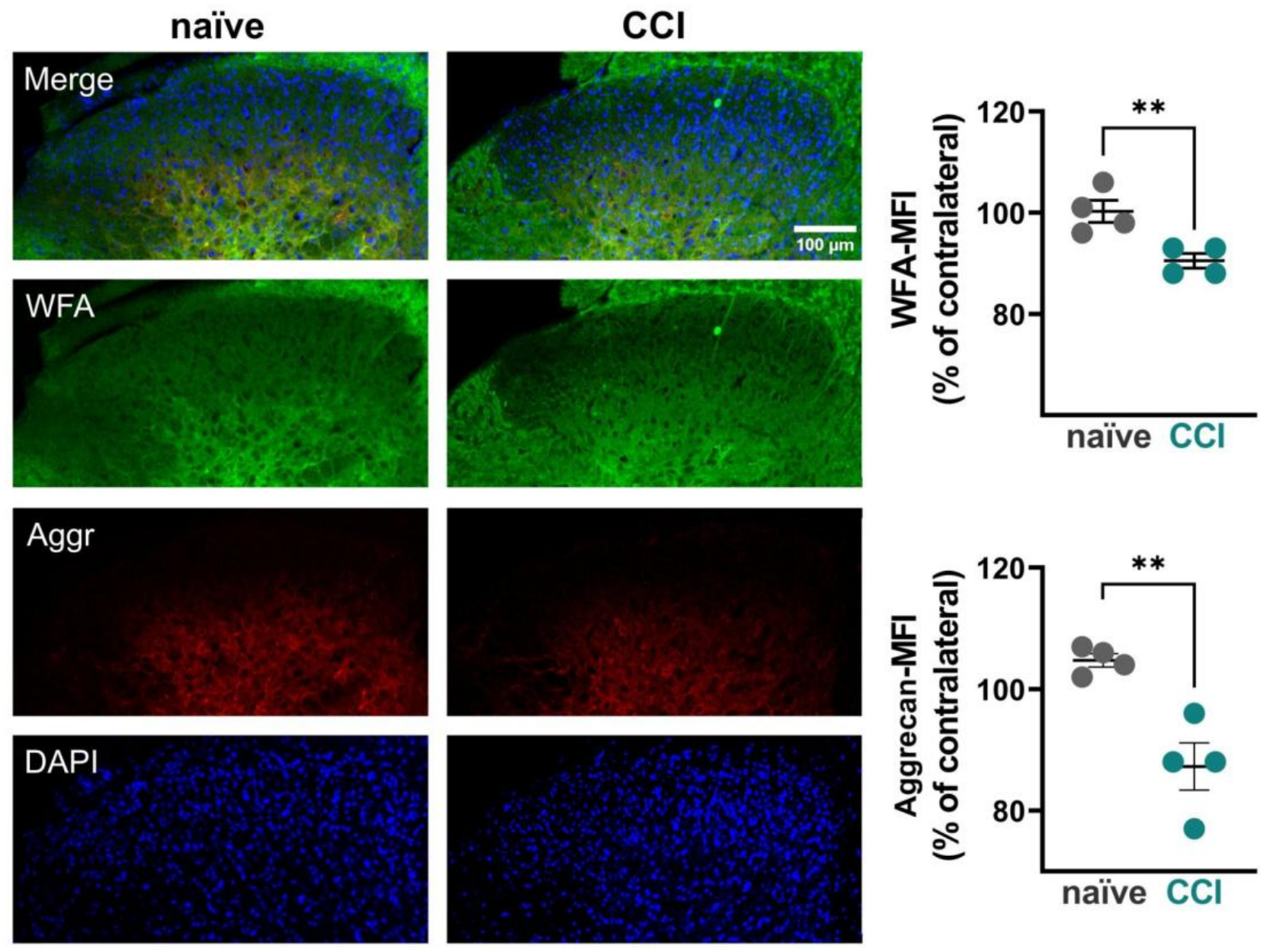
Reduced ECM labeling in the spinal cord dorsal horn 19 days after CCI. Representative immunofluorescence images showing WFA (green), aggrecan (red), and DAPI (blue) in naïve (left) and 19 days after CCI (right) mice. Graphs show WFA (top) and aggrecan (bottom) mean fluorescence intensity (MFI), expressed as a percentage of the contralateral side. Data are mean ± SEM. n = 4 animals per group. For WFA: p = 0.0097, t₆ = 3.736; for aggrecan: p = 0.0050, t₆ = 4.314 (unpaired Student’s t-test). **p < 0.01 vs. naïve. Scale bar = 100 µm.

Quantification of mean fluorescence intensity (MFI), expressed as a percentage of the contralateral side, confirmed a significant reduction in both WFA and aggrecan signals in the ipsilateral dorsal horn of CCI animals (Figure 2).

### 2) DCA restores Extracellular Matrix Components Immunoreactivity Following CCI

To determine whether DCA treatment could prevent or reverse CCI-induced changes in ECM components, we examined the temporal profiles of WFA (Figure 3) and aggrecan (Figure 4) immunoreactivity in laminae II of the spinal dorsal horn at 3, 7, and 19 dpl, comparing vehicle- and DCA-treated animals at each time point.

**Figure 3.**
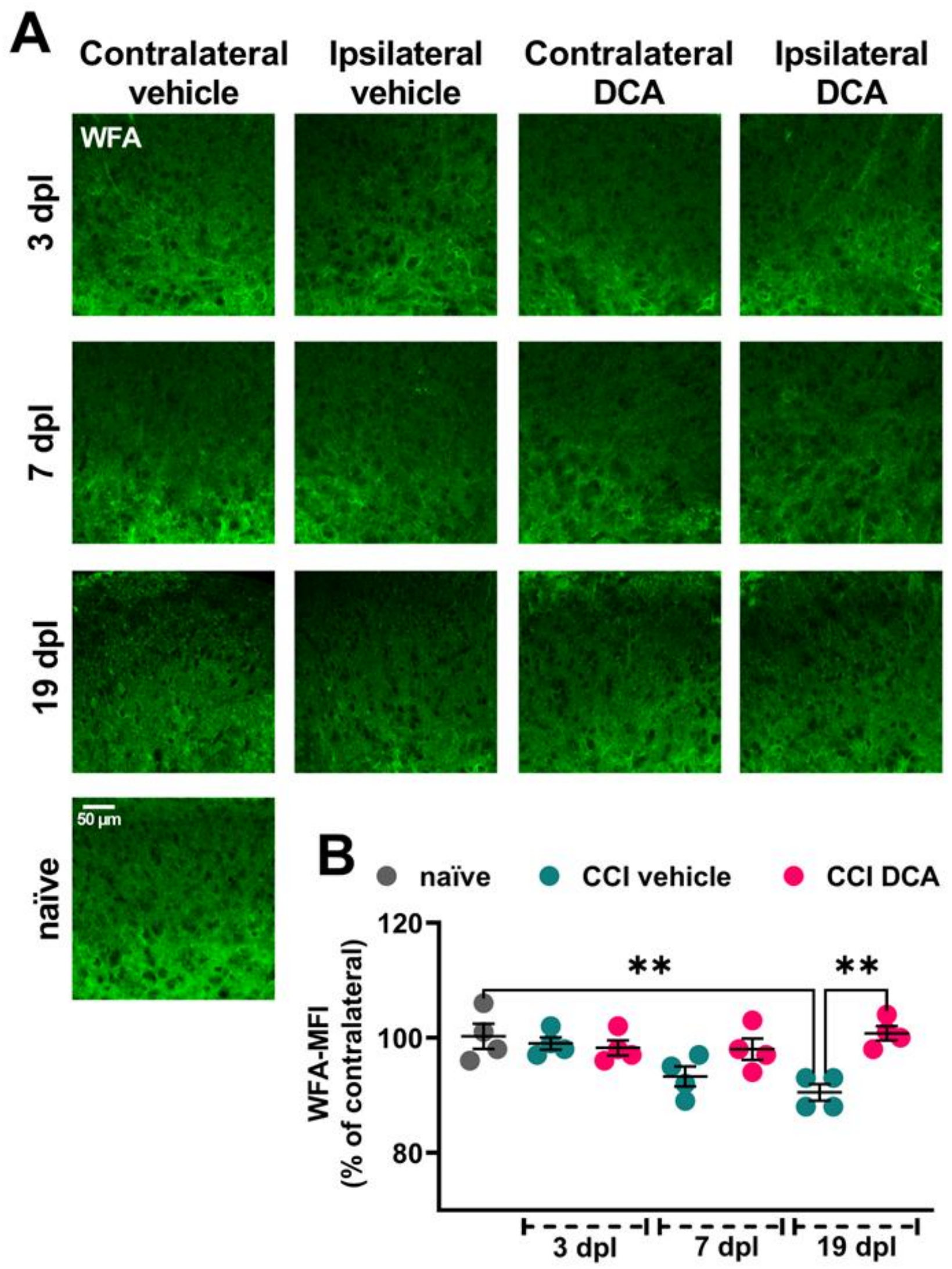
DCA prevents the reduction in WFA labeling following CCI. **(A)** Representative confocal images showing WFA (green) immunoreactivity in laminae II of the contralateral and ipsilateral dorsal horn at 3, 7, and 19 dpl in vehicle- and DCA-treated mice; naïve mice are shown for comparison. **(B)** WFA MFI is expressed as a percentage of the contralateral side. Data are mean ± SEM. n = 4 animals per group. One-way ANOVA (F_6, 21_ = 5.715, p = 0.0012) followed by Tukey’s multiple comparisons test; **p < 0.01 vs. those indicated. Scale bar = 50 µm.

**Figure 4.**
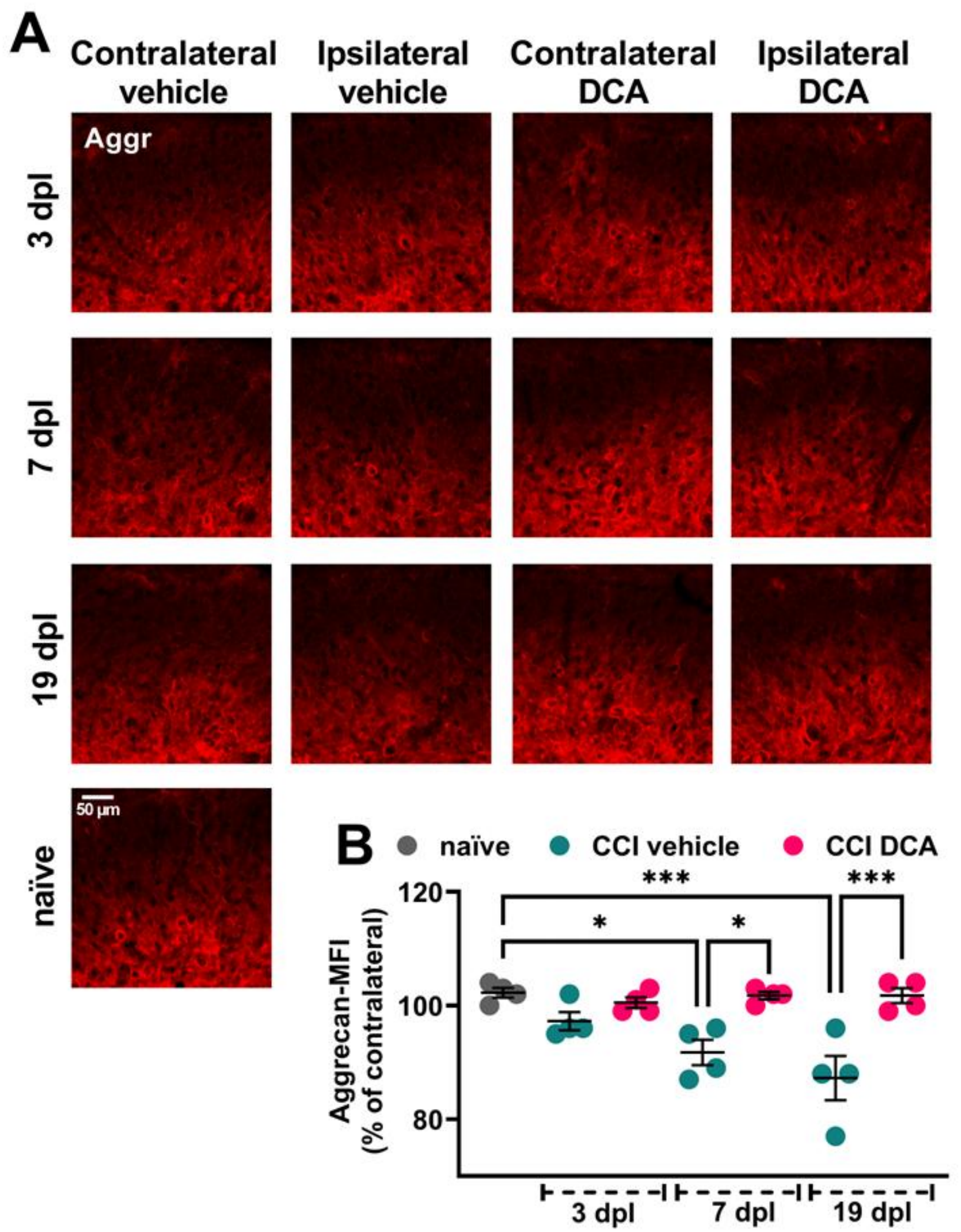
DCA prevents the reduction in aggrecan labeling following CCI. **(A)** Representative confocal images showing aggrecan (red) immunoreactivity in laminae II of the contralateral and ipsilateral dorsal horn at 3, 7, and 19 dpl in vehicle- and DCA-treated mice; naïve mice are shown for comparison. **(B)** Aggrecan MFI is expressed as a percentage of the contralateral side. Data are mean ± SEM. n = 4 animals per group. One-way ANOVA (F _6, 21_ = 9.078, p < 0.0001) followed by Tukey’s multiple comparisons test; *p < 0.05 and ***p < 0.001 significantly different from those indicated. Scale bar = 50 µm.

WFA labeling in the ipsilateral dorsal horn exhibited a time-dependent reduction following CCI. This decrease became statistically significant at 19 dpl relative to the corresponding contralateral side, indicating a progressive loss of WFA-positive ECM components during persistent pain. Importantly, DCA treatment prevented this reduction, preserving WFA immunoreactivity in the ipsilateral dorsal horn throughout the observation period (Figure 3A). Quantitative analysis of WFA MFI, expressed as a percentage of the corresponding contralateral value, confirmed these changes (Figure 3B). Aggrecan immunoreactivity also showed a progressive reduction in the ipsilateral dorsal horn following CCI, with the most pronounced changes occurring at 7 and 19 dpl (Figure 4A). Quantitative analysis of aggrecan MFI confirmed these reductions and revealed highly significant differences between experimental conditions (Figure 4B).

In contrast to vehicle-treated animals, DCA-treated mice showed preservation of aggrecan immunoreactivity, preventing the lesion-induced decrease throughout the time course examined (Figure 4). WFA and aggrecan MFI were expressed as a percentage of the corresponding contralateral value. Comparison of the temporal profiles of both markers revealed differences in time courses of injury-induced reduction and response to DCA treatment. Specifically, WFA immunoreactivity decreased significantly relative to naïve controls only at 19 dpl, at which timepoint DCA treatment significantly prevented this reduction, restoring levels to those of naïve mice (Figure 3). In contrast, aggrecan immunoreactivity showed an earlier decline, becoming significantly reduced compared with naïve animals already at 7 dpl and further decreasing at 19 dpl. DCA treatment significantly preserved aggrecan levels from 7 dpl through 19 dpl (Figure 4). These findings suggest that DCA differentially influences the restoration or maintenance of specific ECM components during spinal cord plasticity associated with persistent pain.

### 3) DCA Restores Inhibitory Synaptic Marker Immunoreactivity Following CCI

To determine whether the changes in ECM organization were accompanied by alterations in the spinal inhibitory system, we next examined GAD67 immunoreactivity in the superficial dorsal horn at 19 days after CCI. This time point was selected because the reductions in aggrecan and WFA labeling were particularly evident at this stage. GAD67 is the predominant glutamate decarboxylase isoform involved in GABA synthesis in mature neurons and is widely used as a marker of GABAergic neurons and their processes, including inhibitory axonal terminals.

In naïve animals, GAD67 immunoreactivity was prominent in the superficial dorsal horn, particularly in lamina II, where it exhibited a dense punctate distribution throughout the neuropil. This pattern is consistent with the abundance of GABAergic neuronal processes and inhibitory terminals in this region (Mackie et al., 2003). Following CCI, GAD67 immunoreactivity was significantly reduced in the ipsilateral dorsal horn compared with the contralateral side (Figure 5), indicating a decrease in the GAD67-positive component of the local inhibitory system. This reduction may reflect changes in GAD67 content within GABAergic neurons and/or their axonal terminals, potentially involving structural remodeling of inhibitory elements.

**Figure 5.**
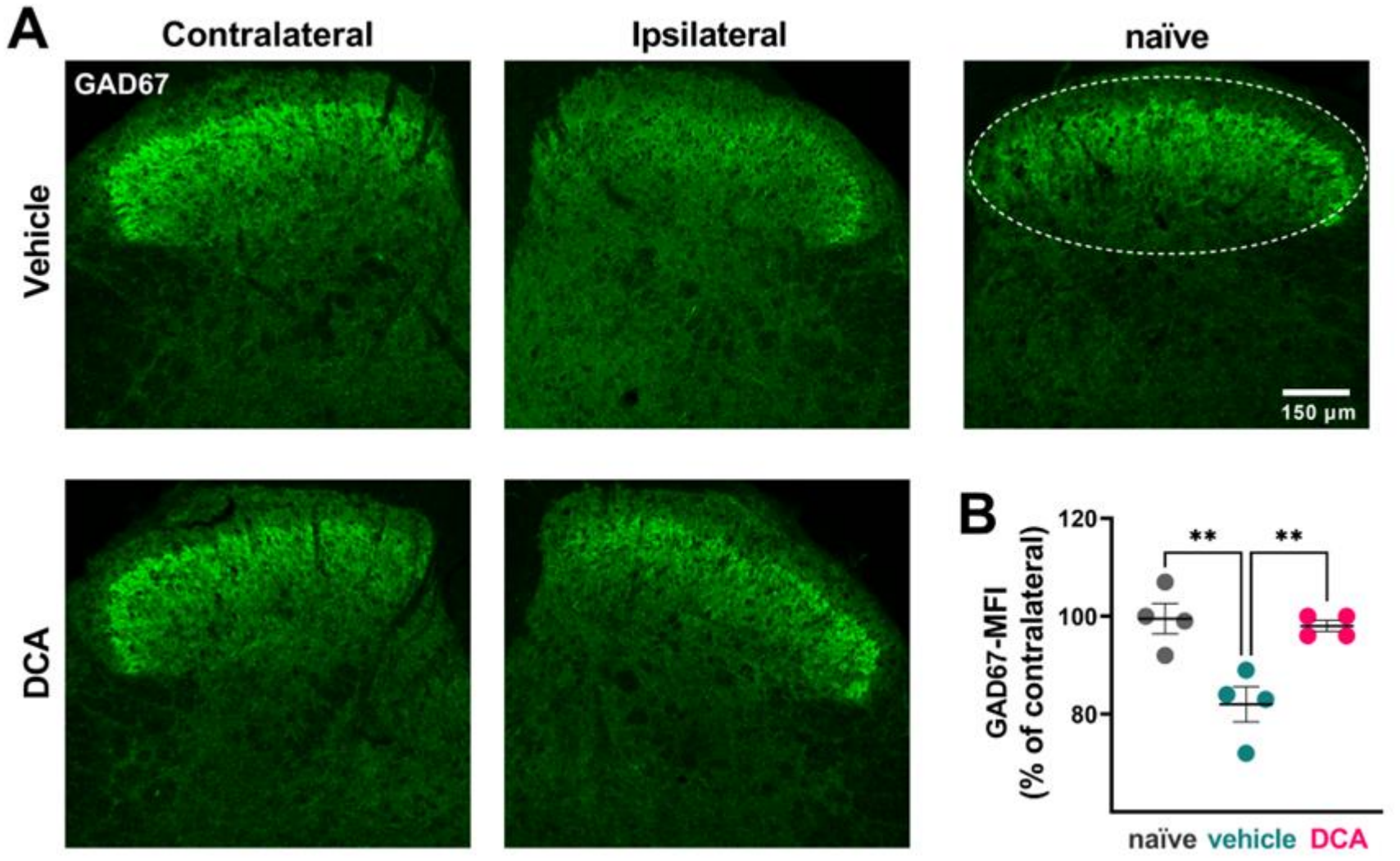
DCA prevents the CCI-induced reduction in GAD67 immunoreactivity in the superficial dorsal horn. **(A)** Representative confocal images showing GAD67 (green) immunoreactivity in lamina II of the contralateral and ipsilateral dorsal horn in vehicle- and DCA-treated mice at 19 dpl; naïve mice are shown for comparison (dashed line indicates the analyzed region). **(B)** GAD67 MFI, expressed as a percentage of the contralateral side. Data are mean ± SEM. n = 4 animals per. One-way ANOVA (F _2, 9_ = 11.97, p = 0.0029) followed by Tukey’s multiple comparisons test; **p < 0.01, significantly different from those indicated. Scale bar = 150 µm.

Notably, DCA treatment prevented the CCI-associated reduction in GAD67 MFI, maintaining labeling closer to the levels observed in naïve animals (Figure 5B). Thus, the preservation of GAD67 labeling following DCA treatment occurred alongside the previously observed protection of aggrecan and WFA immunoreactivity (Figures 3 and 4).

### 4) DCA Restores Excitatory Synaptic Markers Following CCI

To evaluate excitatory synaptic changes associated with CCI, western blot analyses of the postsynaptic marker PSD-95 and the presynaptic glutamatergic marker vGLUT2 were performed in lumbar spinal cord tissue. CCI increased expression of both the 95 kDa PSD-95 band and the 64 kDa vGLUT2 band compared with naïve animals, consistent with previous reports (Kuner & Flor, 2017; Tao et al., 2003; Todd, 2010). While DCA treatment did not significantly modify PSD-95 expression (Supplementary Figure S4A, C), it significantly reduced vGLUT2 immunoreactivity in CCI mice (Supplementary Figure S4A, B).

To assess the anatomical distribution of PSD-95 and vGLUT2 immunoreactivity within the spinal dorsal horn, confocal immunofluorescence analyses were performed. PSD-95 was predominantly distributed in the gray matter of the dorsal horn, showing a punctate staining pattern throughout superficial lamina II that progressively decreased toward the ventral horn, consistent with postsynaptic densities (Figure 6A) and in agreement with previous reports (Broadhead et al., 2020). With regard to vGLUT2, immunoreactivity was characterized by numerous discrete punctate structures distributed throughout the neuropil of lamina II, consistent with vGLUT2-positive presynaptic glutamatergic terminals (Figure 6A).

**Figure 6.**
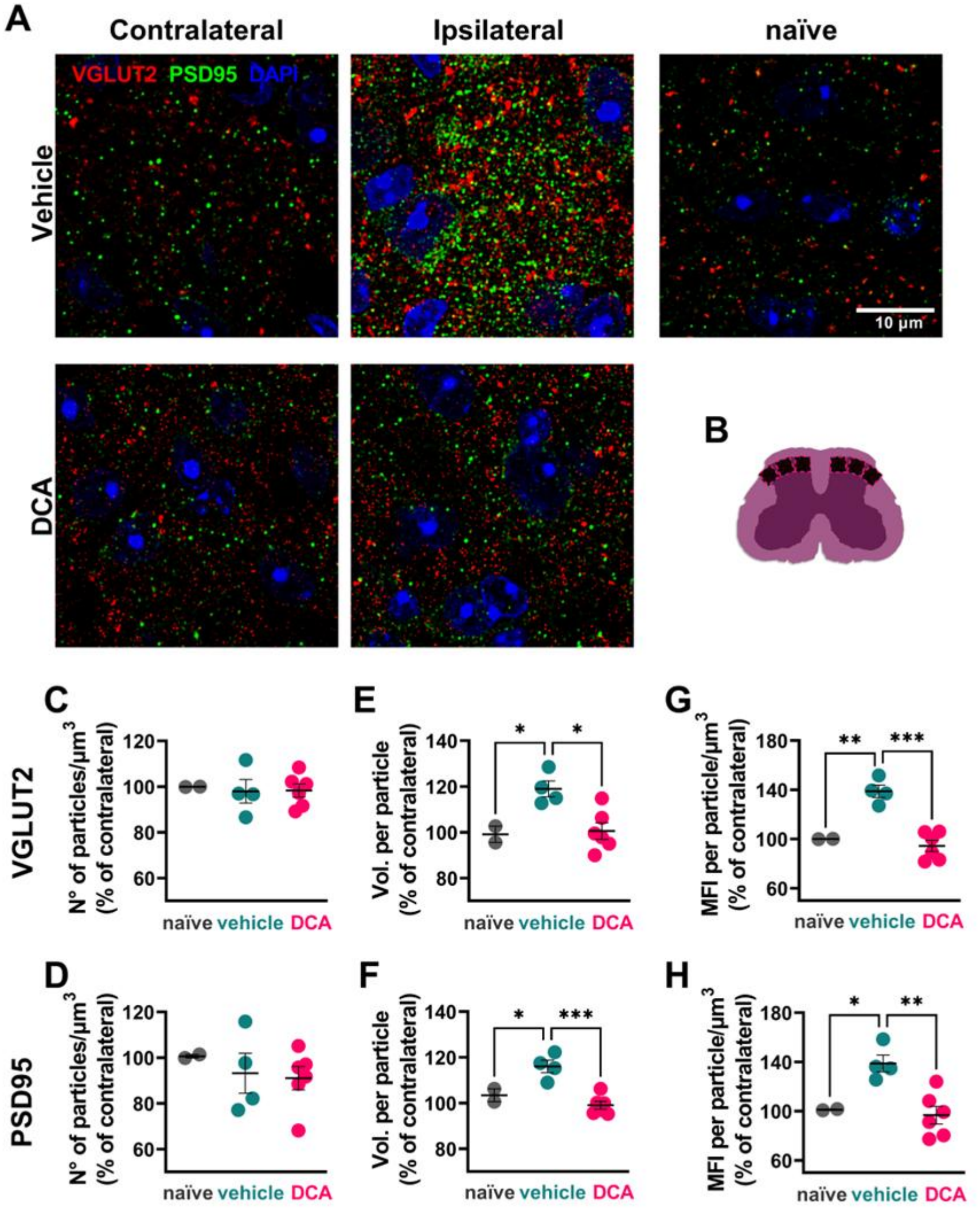
DCA prevents the CCI-induced increase in vGLUT2 and PSD-95 particle volume and fluorescence intensity in the superficial dorsal horn. **(A)** Representative merged confocal images showing vGLUT2 (red), PSD-95 (green), and DAPI (blue) in laminae II of the contralateral and ipsilateral dorsal horn in vehicle- and DCA-treated mice at 19 dpl; naïve mice are shown for comparison. **(B)** Schematic representation of the spinal cord indicating the analyzed regions in laminae II. **(C–H)** Quantification of vGLUT2 **(C, E, G)** and PSD-95 **(D, F, H)** particles from confocal z-stacks, showing particle density (**C, D**; number of particles/µm³), volume per particle (**E, F**), and MFI per particle/µm³ (**G, H**), expressed as a percentage of the contralateral side. Data are mean ± SEM. n = 2 (naïve), 4 (CCI vehicle), and 6 (CCI DCA) animals per group. One-way ANOVA followed by Tukey’s multiple comparisons test: vGLUT2 particle density (**C**), F _2, 9_ = 0.0442, p = 0.9570; PSD-95 particle density (**D**), F _2, 9_ = 0.3633, p = 0.7051; vGLUT2 volume (**E**), F _2, 9_ = 7.592, p = 0.0117; PSD-95 volume (**F**), F _2, 9_ = 16.52, p = 0.0010; vGLUT2 MFI (**G**), F _2, 9_ = 24.37, P = 0.0002; PSD-95 MFI (**H**), F _2, 9_ = 9.451, p = 0.0061. *p < 0.05, **p < 0.01, and ***P < 0.001 significantly different from those indicated. Scale bar = 10 µm.

Based on this anatomical characterization, we next performed two complementary analyses of confocal images acquired from lamina II of the spinal dorsal horn. First, vGLUT2- and PSD-95-positive puncta were independently quantified in a 3D analysis to assess their abundance and anatomical distribution (Figure 6).

This analysis showed that CCI did not significantly alter the number of PSD-95- or vGLUT2-positive structures (Figure 6C, D), in contrast to previous reports (Huang et al., 2018). However, CCI induced changes in their structural features, with both vGLUT2-positive (Figure 6E, G) and PSD-95-positive (Figure 6F, H) structures showing increased volume and higher MFI in the ipsilateral spinal cord compared with the contralateral side and naïve animals. Thus, the changes observed in our study reflect remodeling of the three-dimensional characteristics and immunofluorescence signal of existing pre- and postsynaptic structures rather than an increase in their overall number. Notably, ipsilateral PSD-95 and vGLUT2 immunoreactivity was significantly reduced in DCA-treated CCI mice compared with vehicle-treated mice (Figure 6).

### 5) DCA Attenuates CCI-Induced Increases in PSD-95/vGLUT2-Positive Excitatory Synaptic Contacts

Since vGLUT2 is highly enriched in glutamatergic nociceptive afferents terminating in superficial dorsal horn laminae (Clarke et al., 2011; Rogoz et al., 2012), we next investigated the spatial association between vGLUT2- and PSD-95-positive structures by quantifying their apposition as an indicator of putative excitatory synaptic contacts, as described in the Methods (Supplementary Figure S2). The dimensions and MFI of each punctum were measured individually to characterize the morphology of putative presynaptic (vGLUT2-positive) and postsynaptic (PSD-95-positive) specializations.

Confocal analysis revealed extensive apposition between PSD-95 puncta and vGLUT2-positive terminals within lamina II (Figure 7A), supporting the localization of PSD-95 at nociceptive excitatory synapses. Interestingly, although the number of vGLUT2- and PSD-95-positive structures considered separately was not increased by CCI, the number of vGLUT2/PSD-95-apposed structures was significantly increased following nerve lesions. This increase in vGLUT2/PSD-95 apposition was prevented by DCA treatment, which restored the number of apposed structures toward control levels (Figure 7C). In addition, the MFI of each component (vGLUT2 and PSD-95) within vGLUT2–PSD-95 appositions increased markedly after CCI and was restored to control levels by DCA treatment (Figure 7D, E). These findings indicate that CCI increased the spatial association between putative presynaptic glutamatergic terminals and postsynaptic specializations and the MFI of both components. This effect was attenuated by metabolic modulation with DCA.

**Figure 7.**
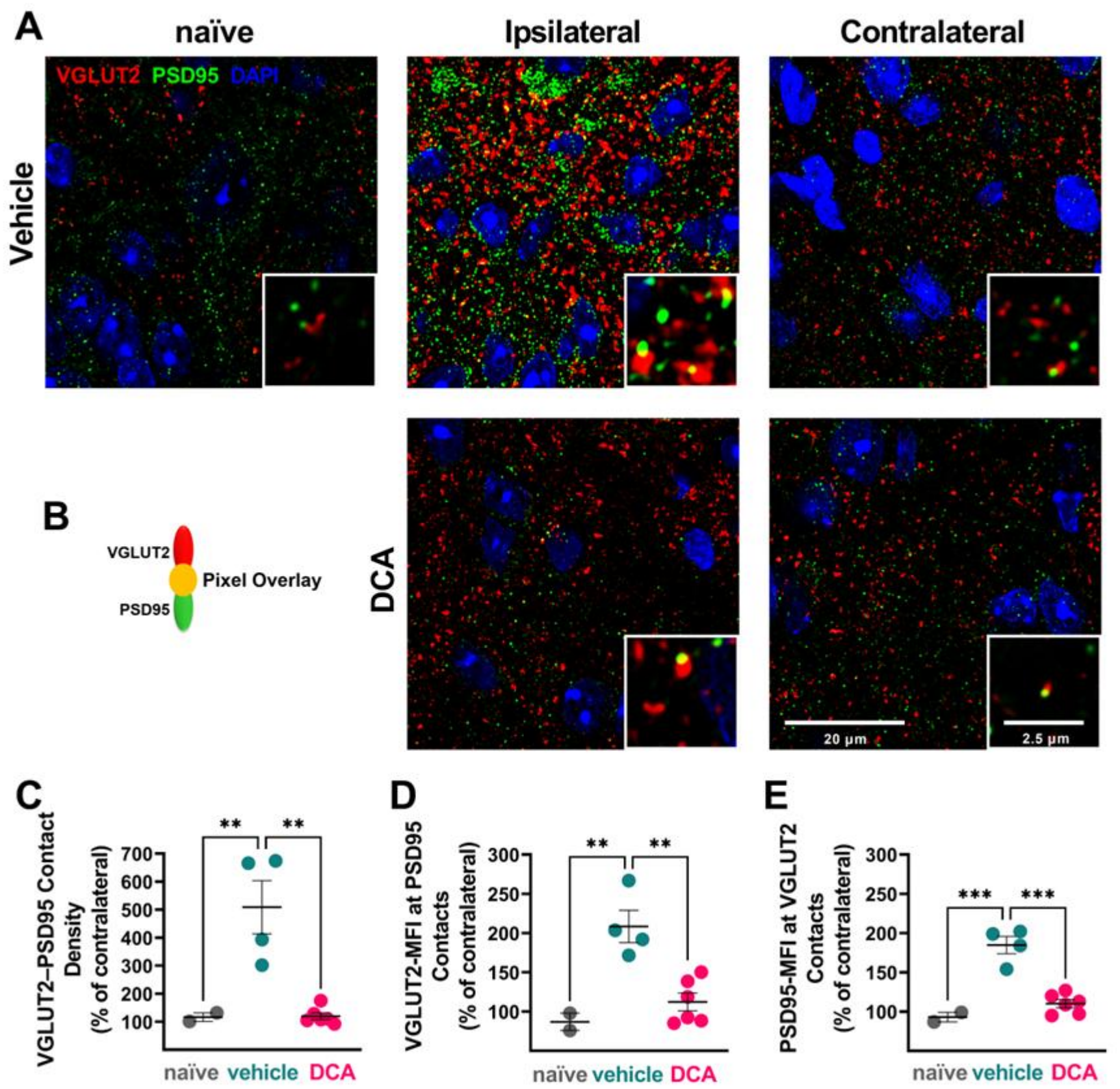
DCA prevents the CCI-induced increase in vGLUT2–PSD-95 synaptic contacts and fluorescence intensity in the superficial dorsal horn. **(A)** Representative merged confocal images showing vGLUT2 (red), PSD-95 (green), and DAPI (blue) in laminae II of the contralateral and ipsilateral dorsal horn in vehicle- and DCA-treated mice at 19 dpl; naïve mice are shown for comparison. Insets show higher-magnification views of vGLUT2–PSD-95 contacts with pixel overlap in yellow. **(B)** Schematic representation of vGLUT2–PSD-95 pixel overlap. **(C–E)** Quantification of vGLUT2–PSD-95 contact density (**C**), vGLUT2 mean fluorescence intensity (MFI) at PSD-95 contacts (**D**), and PSD-95 MFI at vGLUT2 contacts (**E**), expressed as a percentage of the contralateral side. Data are mean ± SEM. n = 2 (naïve), 4 (CCI vehicle), and 6 (CCI DCA) animals per group. One-way ANOVA followed by Tukey’s multiple comparisons test: contact density (**C**), F _2, 9_ = 16.13, p = 0.0011; vGLUT2 MFI (**D**), F _2, 9_ = 14.20, p = 0.0016; PSD-95 MFI (**E**), F _2, 9_ = 33.16, p < 0.0001. **p < 0.01 and ***p < 0.001, significantly different from those indicated. Scale bars = 20 µm (main panels) and 2.5 µm (insets).

## Discussion

In this study, we provide further evidence of extracellular matrix remodeling in the spinal cord in the context of chronic pain (Sánchez-Ventura et al., 2022). Following CCI, we observed a marked reduction in the extracellular matrix components aggrecan and WFA, indicating disruption of the diffuse extracellular matrix organization. These changes were accompanied by alterations in excitatory and inhibitory synaptic markers, consistent with the synaptic remodeling associated with chronic pain. Importantly, DCA-mediated metabolic modulation restored aggrecan and WFA immunoreactivity and normalized alterations in excitatory and inhibitory synaptic markers. Thus, mitochondrial metabolic modulation was associated with coordinated recovery of extracellular matrix and synaptic organization, identifying ECM remodeling as an additional component of spinal structural plasticity associated with chronic pain.

The superficial laminae of the spinal dorsal horn, particularly laminae II, are key sites for processing and modulating nociceptive information. These regions receive direct inputs from primary nociceptive afferents, mainly Aδ and C fibers, and contain complex networks of excitatory glutamatergic and inhibitory GABAergic and glycinergic interneurons that regulate nociceptive transmission (Todd, 2010; Yasaka et al., 2010). In this context, ECM is increasingly recognized as an important regulator of spinal nociceptive circuits. Tansley et al. showed that PNI promotes microglia-mediated degradation of PNNs surrounding lamina I projection neurons, with selective loss of glycosaminoglycans and consequent enhancement of pain-related responses (Tansley et al., 2022).

Interestingly, lamina II, a region characterized by high levels of synaptic plasticity following lesion, lacks organized PNNs (Galtrey et al., 2008; Vitellaro-Zuccarello et al., 2007), a feature that has been associated with the development of neuropathic pain (Woolf et al., 1992). In this context, we observed extracellular matrix labeling throughout lamina II of the spinal dorsal horn, which appeared to extend beyond organized perineuronal structures (Galtrey et al., 2008; Vitellaro-Zuccarello et al., 2007). Thus, the marked reduction in aggrecan and WFA labeling following CCI likely reflects remodeling of the diffuse ECM rather than alterations in PNNs. This remodeling may be related to the high plasticity of dorsal horn circuits in response to persistent nociceptive input as noted above, which undergo substantial synaptic reorganization after PNI (Kohno et al., 2003; Woolf et al., 1992). Notably, DCA treatment restored the labeling of these ECM components, suggesting that mitochondrial metabolic modulation may contribute to the maintenance or recovery of extracellular matrix organization in the spinal dorsal horn.

In contrast to previous reports, our findings show a reduction in both WFA and aggrecan at the diffuse component of ECM not associated with PNNs. This difference suggests that CCI may induce a broader remodeling of the extracellular matrix than the selective GAG removal previously described after PNI (Tansley et al., 2022). Because diffuse ECM and PNNs constrain structural and functional plasticity, their remodeling could provide a permissive environment for the synaptic reorganization observed in the dorsal horn.

Interestingly, the temporal profile of ECM alterations observed here is consistent with the glial reactivity previously characterized in this model by Lagos-Rodríguez et al. (2020). The pronounced reduction in aggrecan and WFA immunoreactivity at 19 days post-CCI occurred when astrocytic reactivity was maximal, whereas microglial reactivity, which increased during the acute phase, was comparatively low. This temporal correspondence raises the possibility that glial cells contribute to ECM remodeling in the dorsal horn. Astrocytes are important sources and regulators of CNS ECM components, including chondroitin sulfate proteoglycans such as aggrecan, brevican, neurocan and versican (Giamanco & Matthews, 2012; Wiese et al., 2012; Zimmermann & Dours-Zimmermann, 2008). Microglia may also contribute by releasing matrix-degrading proteases and phagocytosing ECM components (Crapser et al., 2021). Notably, activated microglia can engulf glycosaminoglycan components of spinal cord perineuronal nets, promoting matrix degradation and neuropathic pain hypersensitivity (Tansley et al., 2022). Although glial cells were not directly examined in the present study, these findings support their potential involvement in the ECM changes observed, with astrocytes being particularly relevant at the chronic stage investigated here.

Because both PNNs and the diffuse ECM can constrain structural and functional plasticity, their remodeling may create a permissive environment for synaptic reorganization associated with central sensitization. This is particularly relevant in lamina II of the spinal dorsal horn, a key region for nociceptive processing and activity-dependent synaptic plasticity underlying central sensitization (Ikeda et al., 2009; Kuner & Flor, 2017). Given the role of the ECM in regulating synaptic stability and plasticity, its remodeling following nerve lesion may contribute to alterations in synaptic organization and excitatory/inhibitory balance, which are recognized features of chronic pain. Consistent with this hypothesis, we observed synaptic remodeling following nerve lesion, as described below, supporting a potential link between ECM alterations and synaptic plasticity in persistent pain.

The reduction in GAD67 immunoreactivity and its restoration by DCA followed a time course similar to that of the ECM markers, suggesting that metabolic intervention was associated with the preservation of both ECM labeling and GABAergic inhibitory markers in the spinal dorsal horn after nerve injury. We focused on GAD67 because of its role in maintaining intracellular GABA levels, in contrast to GAD65, which is more closely associated with activity-dependent GABA synthesis (Soghomonian & Martin, 1998). Although these findings do not establish a causal relationship between ECM alterations and changes in the inhibitory system, they suggest that these components undergo coordinated changes during neuropathic pain development.

Concerning excitatory synaptic markers, CCI did not alter the overall number of PSD-95- or vGLUT2-positive puncta when analyzed separately, but increased the number of vGLUT2–PSD-95 appositions. This apparent discrepancy may partly reflect the increased MFI of individual puncta, which could make closely spaced structures more readily detectable as apposed contacts. Importantly, following the approach of Broadhead et al. (2020), increased PSD-95 MFI may reflect greater abundance or density of subsynaptic protein nanoclusters, which are associated with enhanced synaptic strength. Thus, the increased PSD-95 MFI, together with the greater number of vGLUT2–PSD-95 appositions following CCI, is consistent with enhanced organization and strengthening of excitatory synaptic connections in the superficial dorsal horn, as previously described in chronic pain models (Park et al., 2016). While the behavioral data confirm the development of pain-related hypersensitivity, our findings point to structural remodeling of excitatory synaptic contacts in the spinal dorsal horn as a potential underlying mechanism. However, they do not exclude the contribution of plastic changes at other levels of the nociceptive pathway. Nevertheless, as our measurements were obtained using conventional confocal microscopy, changes in nanocluster organization remain an interpretation rather than a directly demonstrated mechanism. Furthermore, electrophysiological studies will be required to establish whether these structural changes are accompanied by increased excitatory synaptic strength.

Notably, DCA attenuated pain-associated alterations in both excitatory and inhibitory synaptic components, suggesting that metabolic modulation may help restore synaptic balance and contribute to the improvement in pain-related behaviors.

One possible explanation for the effects of DCA on ECM and synaptic remodeling is its action on glial cells, particularly astrocytes. Although DCA is not cell-specific, astrocytes may represent an important target of metabolic modulation, as their pyruvate oxidation is strongly constrained by PDH phosphorylation. Indeed, previous studies showed that DCA enhances oxidative metabolism and reduces lactate production preferentially in astrocytes (Itoh et al., 2003), and that cultured astrocytes exhibit higher PDHα phosphorylation than neurons, which is reduced by DCA treatment (Halim et al., 2010). By shifting astrocyte metabolism toward greater mitochondrial pyruvate oxidation, DCA could modify their metabolic and secretory profiles, thereby influencing the extracellular environment. This is particularly relevant given the role of astrocytes in regulating both ECM composition and synaptic organization. Astrocyte-derived Neurocan, for example, has been shown to regulate inhibitory synapse formation and function (Irala et al., 2024), while astrocytic contacts are associated with distinct structural characteristics of PSD-95-positive postsynaptic specializations (Broadhead et al., 2020). Furthermore, astrocytic release of lactate and matrix metalloproteinases may contribute to extracellular acidification and ECM degradation (Milligan & Watkins, 2009; Vallejo et al., 2010; Kato et al., 2005), processes that could be influenced by DCA-mediated metabolic reprogramming. Nevertheless, microglia may also contribute to these effects, given their established roles in regulating perisynaptic ECM and synaptic remodeling, as well as their metabolic plasticity (Crapser et al., 2021). Thus, glial metabolic modulation, particularly in astrocytes but potentially also involving microglia, may provide a link between DCA treatment and the observed changes in ECM and synaptic organization.

Together, our findings support a model in which reduced mitochondrial respiration, extracellular matrix remodeling, and synaptic plasticity are interconnected components in the chronification of pain. In this framework, improving mitochondrial function through metabolic modulation may not only restore cellular bioenergetics but also promote extracellular matrix remodeling and limit maladaptive synaptic reorganization in the dorsal horn, providing a potential mechanistic explanation for the attenuation of chronic pain-related behaviors.

## Supporting information

Supplementary images

## Acknowledgements/Disclosures

The authors declare no competing interests. ChatGPT (OpenAI) was used to assist with language editing and improving the clarity and readability of selected portions of the manuscript. All AI-assisted text was critically reviewed and revised by the authors, who take full responsibility for the final content of the manuscript.

## Author’s contributions

VLR: Design and experimental procedures, data processing, image analysis, graphic design, manuscript writing

EM: Image analysis, manuscript writing

RY: Experimental procedures, data processing

NL: Experimental design, Animal surgery, manuscript writing

JN: Experimental design, data analysis, manuscript writing

PC: Experimental design, data analysis, manuscript writing

## Funding

Agencia Nacional de Investigación e Innovación (ANII) fellowship to VLR; FCE_1_2023_1_175758 to JN, Comisión Sectorial de Investigación Científica (CSIC)-Universidad de la República (UDELAR), Programa Iniciación a la Investigación, Grant #87 to VLR; CSIC-UDELAR, Grupos I+D, Grant #1104 to PC; I+D, Grant #359 to NL and PC

## Conflicts of interest

### Abbreviations

Aggr: Aggrecan
CCI: Chronic constriction injury
CSPGs: Chondroitin-sulfate proteoglycans
DCA: Dichloroacetate
ECM: Extracellular matrix
GABA: γ-aminobutyric acid
GAD67: Glutamate decarboxylase 67
PDH: Pyruvate dehydrogenase
PDK: Pyruvate dehydrogenase kinase
PNI: Peripheral nerve injury
PNNs: Perineuronal nets
PSD-95: Post-Synaptic Density Protein 95
PWL: Paw withdrawal latency
vGLUT2: Vesicular glutamate transporter 2
WFA: Wisteria floribunda agglutinin

## Notes

### Competing Interest Statement

The authors have declared no competing interest.

