## Supplementary images for "Metabolic modulation induces extracellular matrix and synaptic remodeling at the dorsal horn of the spinal cord in mice with sciatic chronic constriction injury"


### Supplementary figures

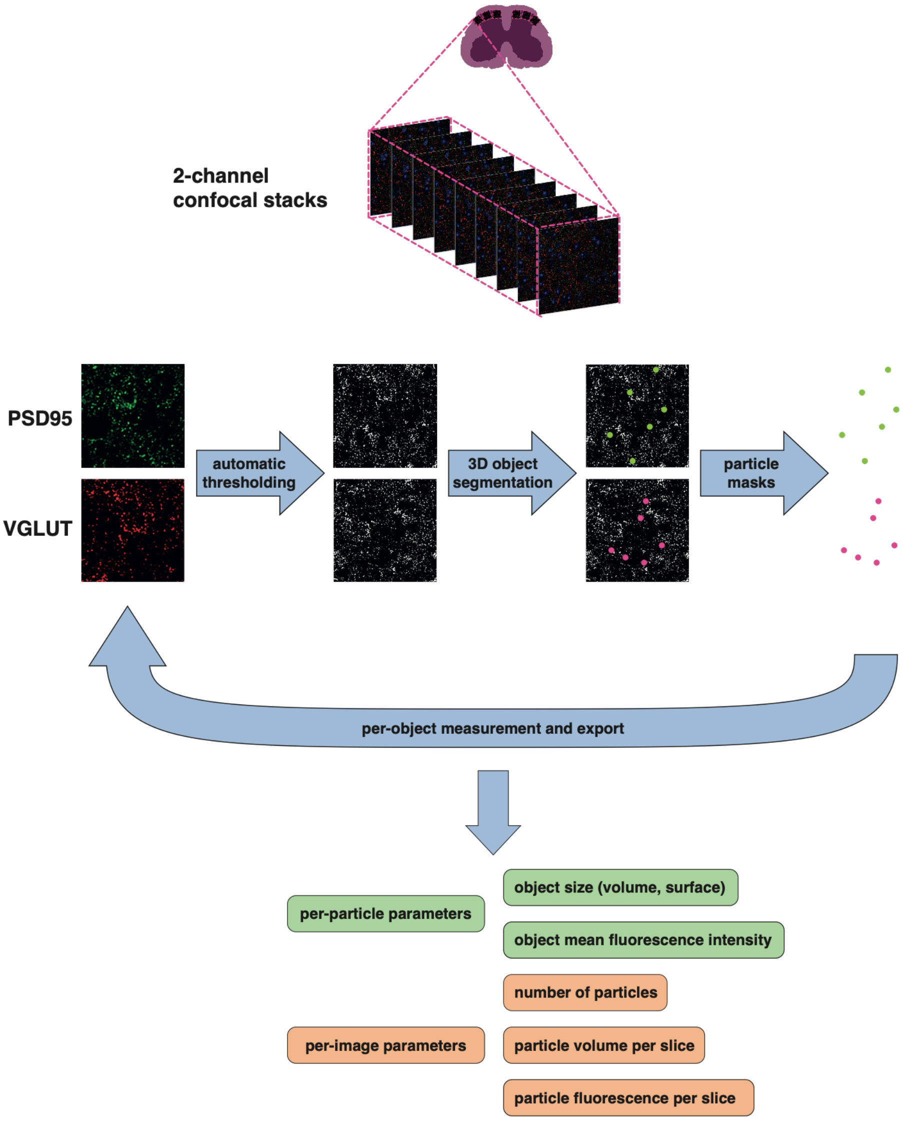

**Supplementary figure S1. Workflow of the ImageJ/Fiji macros used for automated 3D segmentation and quantification of PSD-95- and VGLUT2-immunoreactive puncta.** Segmentation and quantification pipeline. Confocal z-stacks were processed in batch by a custom ImageJ macro (IJ1 macro language), so every image in each experimental group was analyzed with identical parameters and without image-by-image operator input. (1–3) The macro receives one input folder and two output folders, iterates over all files in the input folder, and opens each acquisition file with the Bio-Formats Importer as a hyperstack (XYCZT), splitting it into one grayscale z-stack per channel. (4) In three-channel images, the DAPI channel ($C = 0$) is closed and excluded from the analysis, and the PSD-95 ($C = 1$) and vGLUT2 ($C = 2$) channels are analyzed sequentially; single-channel images are analyzed directly. (5–6) For each marker channel, the stack is duplicated, and the duplicate is binarised using the Otsu automatic thresholding algorithm with a dark background; the threshold is recomputed for each image from its own intensity histogram, so no fixed or operator-defined intensity cut-off is applied. (7) The binary stack is segmented into 3D connected components using the 3D Manager of the 3D ImageJ Suite; each labeled object, which may span several consecutive z-planes, is counted once and is considered one immunoreactive punctum. (8) The binary and label images are then closed, and the 3D object list is applied back to the unmodified grayscale channel, so that all measurements are made on the raw intensity data. (9) `Manager3D_Measure` returns the volume of each object and `Manager3D_Quantif` returns the mean gray value of each object; both result tables are exported as .csv files (one row per punctum). From these tables, the number of particles, the mean particle volume and the mean fluorescence intensity (MFI) per particle were obtained for each image. The 3D Manager is reset, and all windows are closed before the next image, so no region of interest or measurement is carried over between images. All macros are provided as Supplementary Code.

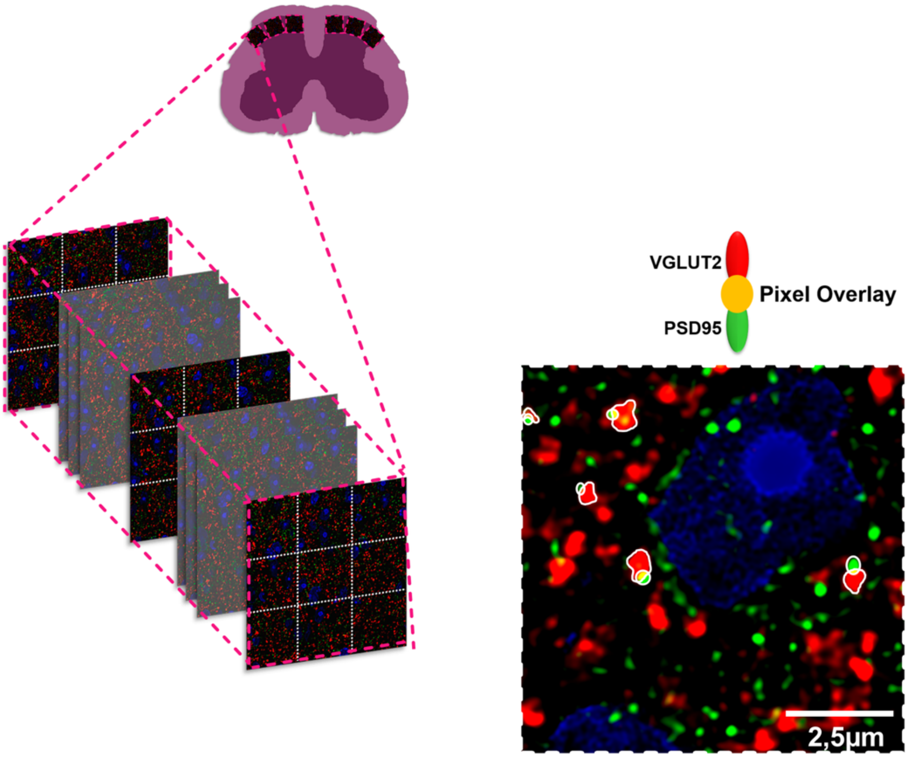


**Supplementary figure S2. Workflow of the image-processing pipeline used for the quantification of vGLUT2–PSD-95 synaptic contacts.** Schematic representation of the six analyzed regions in laminae II of the ipsilateral and contralateral dorsal horn (top), from which confocal z-stacks were acquired. In the expanded z-stack (bottom left), discarded optical planes are shown as semi-transparent layers, whereas the three non-consecutive planes selected for analysis are clearly visible and subdivided by white dashed lines into a 3 × 3 grid. A representative magnified view of one of the five grid subregions used for quantification is shown on the right (bottom right), illustrating vGLUT2 (red), PSD-95 (green), and their pixel overlap (yellow), with white outlines delimiting the segmented vGLUT2–PSD-95 contact components measured for density and mean fluorescence intensity (MFI). Scale bar = 2,5 µm

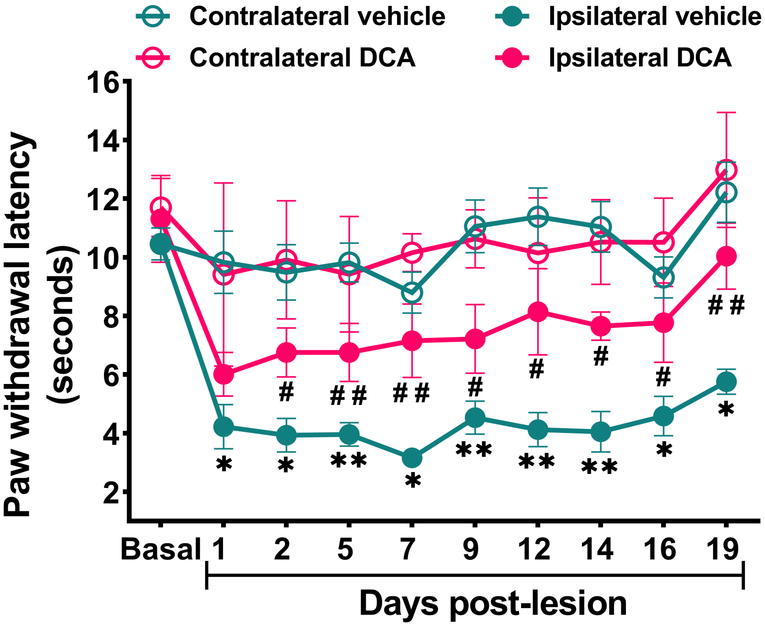


**Supplementary figure S3: DCA reduced pain-related behavior in animals with CCI**. Evolution of thermal hyperalgesia for ipsilateral (filled circles) and contralateral (empty circles) paws of vehicle (teal) and DCA-treated (magenta) mice. Data are mean ± SEM. $n$ = 4–5 mice per group. Two-way RM ANOVA ($F_{3, 14} = 63.60$, $P < 0.0001$) followed by Tukey's multiple comparisons test; $*P < 0.05$ and $**P < 0.01$ vs. contralateral vehicle paw; $^{\#}P < 0.05$ and $^{\#\#}P < 0.01$ vs. ipsilateral vehicle paw.

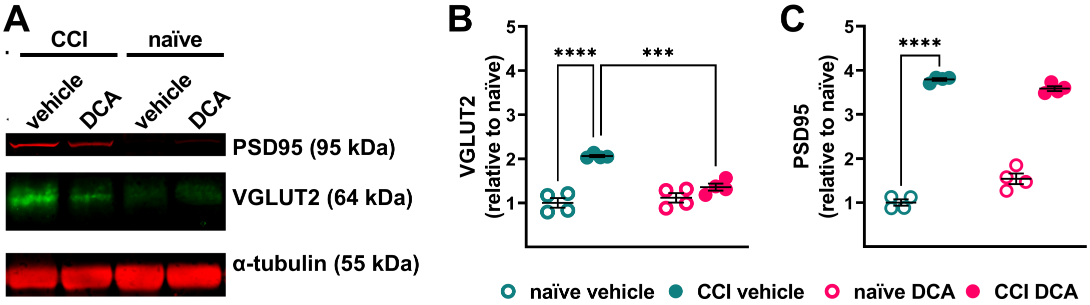


**Supplementary figure S4: vGLUT2 and PSD-95 expression levels increased in the ipsilateral spinal cord following CCI. (A)** Representative immunoblot images of ipsilateral L4–L6 spinal cord samples from vehicle- and DCA-treated naïve and CCI mice at 19 dpl showing PSD-95, vGLUT2, and α-tubulin (loading control). **(B–C)** Densitometric quantification of vGLUT2 **(B)** and PSD-95 **(C)** protein levels, normalized to α-tubulin and expressed relative to naïve vehicle controls. Data are mean ± SEM. $n$ = 4 animals per group. One-way ANOVA followed by Tukey's multiple comparisons test: vGLUT2, $F_{3, 12} = 29.56$, $P < 0.0001$; PSD-95, $F_{3, 12} = 339.10$, $P < 0.0001$. $***P < 0.001$ and $****P < 0.0001$ vs. naïve vehicle or CCI vehicle, as indicated.
