## Supplementary code for "Metabolic modulation induces extracellular matrix and synaptic remodeling at the dorsal horn of the spinal cord in mice with sciatic chronic constriction injury": Puncta3D_segment_and_measure.ijm

```
/*
 * Puncta3D_segment_and_measure.ijm
 * ---------------------------------------------------------------------------
 * Supplementary Code for:
 *   Lagos-Rodriguez V, Miquel E, Yarzabal R, Lago N, Nogueira J, Cassina P.
 *   Metabolic modulation induces extracellular matrix and synaptic remodeling
 *   at the dorsal horn of the spinal cord in mice with sciatic chronic
 *   constriction injury.
 *
 * Author: Ernesto Miquel
 *   Unidad Academica de Histologia y Embriologia, Facultad de Medicina,
 *   Universidad de la Republica, Montevideo, Uruguay.
 *
 * Purpose
 *   Automated 3D segmentation and quantification of PSD-95 and vGLUT2
 *   immunoreactive puncta in confocal z-stacks (Supplementary Figure S1).
 *   Every file in the input folder is processed with identical parameters
 *   and no image-by-image operator input.
 *
 * Requirements
 *   Fiji/ImageJ 1.54 with Bio-Formats, and the 3D ImageJ Suite
 *   (Fiji update site "3D ImageJ Suite"; Ollion et al., 2013,
 *   Bioinformatics 29:1840-1841).
 *
 * Input
 *   One folder of z-stacks readable by Bio-Formats.
 *   Three-channel files: C=0 DAPI (not analysed), C=1 PSD-95, C=2 vGLUT2.
 *   Single-channel files: C=0 is analysed.
 *
 * Output (one .csv per image and channel, one row per 3D object)
 *   Volumes folder:     <file>PSD95.csv, <file>VGLUT.csv  (Manager3D_Measure)
 *   Intensities folder: <file>PSD95.csv, <file>VGLUT.csv  (Manager3D_Quantif,
 *                       measured on the raw, non-thresholded channel)
 *   Note: single-channel files are written with the suffix "PSD95.csv".
 *
 * Pipeline per channel
 *   1. Duplicate the channel stack.
 *   2. Binarise the duplicate with Otsu (dark background), threshold computed
 *      from each image's own histogram.
 *   3. Segment the mask into 3D connected objects with the 3D Manager
 *      (Manager3D_Segment, mask range 128-256). No minimum size filter.
 *   4. Measure object volume and mean gray value on the original channel.
 *   5. Reset the 3D Manager and close all images before the next file.
 *
 * Changes from the version used for the paper (2026-08-05)
 *   Comments and on-screen text translated to English, dead code removed,
 *   and the file path passed to Bio-Formats wrapped in [ ] so paths with
 *   spaces open correctly. No change to the processing steps or parameters.
 *
 * License: [MIT - to be confirmed by the author]
 * ---------------------------------------------------------------------------
 */

#@ File (label = "Input directory", style = "directory") input
#@ File (label = "Output: object volumes", style = "directory") output_vol
#@ File (label = "Output: object intensities", style = "directory") output_fluo

run("Close All");
processFolder(input, output_vol, output_fluo);

// Process every file in the input folder, in alphabetical order
function processFolder(input, output_vol, output_fluo) {
	list = getFileList(input);
	list = Array.sort(list);
	for (i = 0; i < list.length; i++) {
		processFile(input, output_vol, output_fluo, list[i]);
	}
}

function processFile(input, output_vol, output_fluo, file) {
	print("Processing: " + input + File.separator + file);

	// Open the acquisition file as an XYCZT hyperstack, one window per channel
	run("Bio-Formats Importer", "open=[" + input + File.separator + file + "] autoscale color_mode=Colorized split_channels view=Hyperstack stack_order=XYCZT");

	if (isOpen(file + " - C=2")) {
		// ---- Three-channel image: C=0 DAPI (discarded), C=1 PSD-95, C=2 vGLUT2
		selectWindow(file + " - C=0");
		close();

		// ---- PSD-95 (C=1)
		selectWindow(file + " - C=1");
		run("Duplicate...", "duplicate");
		selectWindow(file + " - C=1-1");
		setAutoThreshold("Otsu dark");
		setOption("BlackBackground", true);
		run("Convert to Mask", "method=Otsu background=Dark calculate black");
		run("3D Manager");
		Ext.Manager3D_Segment(128, 256);
		Ext.Manager3D_AddImage();
		selectWindow(file + " - C=1-1-3Dseg");
		close();
		selectWindow(file + " - C=1-1");
		close();
		// Measure on the original (raw) PSD-95 channel
		selectWindow(file + " - C=1");
		Ext.Manager3D_SelectAll();
		Ext.Manager3D_Measure();      // object volume
		print("PSD-95: volumes measured");
		Ext.Manager3D_SaveResult('M', output_vol + File.separator + file + "PSD95.csv");
		Ext.Manager3D_CloseResult('M');
		Ext.Manager3D_Quantif();      // object mean gray value
		print("PSD-95: intensities measured");
		Ext.Manager3D_SaveResult('Q', output_fluo + File.separator + file + "PSD95.csv");
		Ext.Manager3D_CloseResult('Q');
		Ext.Manager3D_CloseResult('3D Quantif');
		Ext.Manager3D_Reset();
		Ext.Manager3D_Close();

		// ---- vGLUT2 (C=2): same steps
		selectWindow(file + " - C=2");
		run("Duplicate...", "duplicate");
		selectWindow(file + " - C=2-1");
		setAutoThreshold("Otsu dark");
		setOption("BlackBackground", true);
		run("Convert to Mask", "method=Otsu background=Dark calculate black");
		run("3D Manager");
		Ext.Manager3D_Segment(128, 256);
		print("vGLUT2: segmented");
		Ext.Manager3D_AddImage();
		print("vGLUT2: objects added to 3D Manager");
		selectWindow(file + " - C=2-1-3Dseg");
		close();
		selectWindow(file + " - C=2-1");
		close();
		// Measure on the original (raw) vGLUT2 channel
		selectWindow(file + " - C=2");
		Ext.Manager3D_SelectAll();
		Ext.Manager3D_Measure();      // object volume
		Ext.Manager3D_SaveResult('M', output_vol + File.separator + file + "VGLUT.csv");
		Ext.Manager3D_CloseResult('M');
		Ext.Manager3D_Quantif();      // object mean gray value
		Ext.Manager3D_SaveResult('Q', output_fluo + File.separator + file + "VGLUT.csv");
		Ext.Manager3D_CloseResult('Q');
		Ext.Manager3D_CloseResult('3D Quantif');
		Ext.Manager3D_Reset();
		Ext.Manager3D_Close();
		run("Close All");

	} else {
		// ---- Single-channel image: analyse C=0 (output suffix "PSD95.csv")
		selectWindow(file + " - C=0");
		run("Duplicate...", "duplicate");
		selectWindow(file + " - C=0-1");
		setAutoThreshold("Otsu dark");
		setOption("BlackBackground", true);
		run("Convert to Mask", "method=Otsu background=Dark calculate black");
		run("3D Manager");
		Ext.Manager3D_Segment(128, 256);
		Ext.Manager3D_AddImage();
		selectWindow(file + " - C=0-1-3Dseg");
		close();
		selectWindow(file + " - C=0-1");
		close();
		// Measure on the original (raw) channel
		selectWindow(file + " - C=0");
		Ext.Manager3D_SelectAll();
		Ext.Manager3D_Measure();      // object volume
		print("Volumes measured");
		Ext.Manager3D_SaveResult('M', output_vol + File.separator + file + "PSD95.csv");
		Ext.Manager3D_CloseResult('M');
		Ext.Manager3D_Quantif();      // object mean gray value
		print("Intensities measured");
		Ext.Manager3D_SaveResult('Q', output_fluo + File.separator + file + "PSD95.csv");
		Ext.Manager3D_CloseResult('Q');
		Ext.Manager3D_CloseResult('3D Quantif');
		Ext.Manager3D_Reset();
		Ext.Manager3D_Close();
		run("Close All");
	}
}
```
