## Supplementary code for "Metabolic modulation induces extracellular matrix and synaptic remodeling at the dorsal horn of the spinal cord in mice with sciatic chronic constriction injury": README.md

# Supplementary Code: 3D segmentation and quantification of PSD-95 and vGLUT2 puncta

Lagos-Rodríguez V, Miquel E, Yarzábal R, Lago N, Nogueira J, Cassina P. *Metabolic modulation induces extracellular matrix and synaptic remodeling at the dorsal horn of the spinal cord in mice with sciatic chronic constriction injury.* Journal of Neurochemistry (submitted).

Code author: Ernesto Miquel, Unidad Académica de Histología y Embriología, Facultad de Medicina, Universidad de la República, Montevideo, Uruguay.

## Contents

`Puncta3D_segment_and_measure.ijm`: ImageJ macro for 3D segmentation of PSD-95 and vGLUT2 puncta and per-object volume and mean intensity (Supplementary Figure S1).

The vGLUT2–PSD-95 contact analysis (Supplementary Figure S2) was done by manual delineation in Fiji, as described in Methods, and is not part of this code.

## Requirements

- Fiji / ImageJ 1.54, with Bio-Formats (bundled with Fiji).
- 3D ImageJ Suite (Fiji: Help > Update... > Manage update sites > tick "3D ImageJ Suite", then restart Fiji). Citation: Ollion J, Cochennec J, Loll F, Escudé C, Boudier T. TANGO: a generic tool for high-throughput 3D image analysis for studying nuclear organization. *Bioinformatics* 2013;29(14):1840–1841 (PMID 23681123).

## `Puncta3D_segment_and_measure.ijm`

### Input

- One folder of confocal z-stacks in any format Bio-Formats can read. In the paper: deconvolved stacks (SVI Huygens software), nine optical sections at 0.21 µm, lamina II of the dorsal horn.
- Channel order in three-channel files: C=0 DAPI (closed, not analysed), C=1 PSD-95, C=2 vGLUT2. Single-channel files are analysed as they are.
- Volumes are reported in the spatial calibration stored in the file, so files must keep their voxel size metadata.

### What it does, per file

1. Opens the file with the Bio-Formats Importer as an XYCZT hyperstack and splits the channels.
2. For each marker channel, duplicates the stack and binarises the duplicate with Otsu (dark background). The threshold is computed from each image's own histogram.
3. Segments the binary stack into 3D connected objects with the 3D Manager (`Manager3D_Segment(128, 256)`). Each object is one punctum.
4. Measures every object on the original, non-thresholded channel: volume (`Manager3D_Measure`) and mean gray value (`Manager3D_Quantif`).
5. Resets the 3D Manager and closes all images before the next file, so nothing carries over between images.

### Output

You choose two folders at start.

- Volumes folder: `<file>PSD95.csv` and `<file>VGLUT.csv`, one row per object.
- Intensities folder: `<file>PSD95.csv` and `<file>VGLUT.csv`, one row per object.
- Single-channel files are written with the suffix `PSD95.csv`.

The per-image values in the paper (number of particles, mean particle volume, mean fluorescence intensity per particle) were computed from these tables: row count, mean of the volume column, and mean of the mean-gray-value column.

### How to run

1. In Fiji, open Plugins > Macros > Run... and choose `Puncta3D_segment_and_measure.ijm`.
2. Choose the input folder and the two output folders in the dialog.
3. Keep other images closed while it runs. The input folder should hold only image files.

## Changes from the version used for the analysis

The analysis was run with the macro as saved on 5 August 2026. In this release, comments and on-screen text are in English and unused commented-out code was removed. One change was made for robustness, without changing any processing step or parameter: the file path passed to Bio-Formats is wrapped in `[ ]` so paths with spaces open.

## License

MIT License. Copyright (c) 2026 Ernesto Miquel.

## Contact

Ernesto Miquel, Unidad Académica de Histología y Embriología, Facultad de Medicina, Universidad de la República, Montevideo, Uruguay.
